# Looped vision transformers retain more of a pathology foundation model per parameter

**DOI:** 10.64898/2026.12.03.771197

**Authors:** Alex C Soupir

## Abstract

Pathology foundation models are accurate but large, and compact students distilled from them are usually judged only by downstream benchmarks. We asked whether weight-tied (looped) vision transformers, which reuse a few blocks across depth, retain more of a pathology foundation model per parameter than conventional students. We distilled UNI2-h (681M parameters) into looped students of 28M and 58M parameters and into untied ViTs matched in parameters or compute, using 945 TCGA kidney slides, and distilled Prov-GigaPath into a looped student for a same-teacher comparison with GigaPath-Flash. At matched parameter counts, looped students reproduced the teacher’s embedding more faithfully than untied students (direct R^2^ 0.805 vs 0.751 at about 60M parameters; 0.763 vs 0.645 at about 25M), and a 28M looped student matched an untied student with twice its parameters. On ovarian slides that no student saw, the advantage roughly doubled (+0.088 and +0.182). Retraining the 2 smallest UNI2-h students with a second seed changed their fidelity by at most 0.008 in R^2^. The same advantage held for the mean patch token, which in both teachers carried information beyond the class token. Against the same teacher, only the looped student retained more of GigaPath than GigaPath-Flash on ovarian tissue (ridge R^2^ 0.598 vs 0.491). An untied student with the looped student’s compute but 5.5 times its parameters remained the most faithful, so the gain is in parameters, not compute. On RCC subtyping and PBRM1 mutation prediction, all of our students matched their teachers, including with few labels, whereas GigaPath-Flash lost PBRM1 signal. Looping is a simple way to make compact pathology encoders keep more of their teacher.

## Introduction

Pathology foundation models have grown to hundreds of millions or billions of parameters. UNI2-h has 681M parameters and Prov-GigaPath’s tile encoder about 1.1B [1, 2]. Their embeddings now underpin many slide-level models, but their size makes them costly to store, fine-tune and deploy, particularly outside large research centers. Several groups have therefore distilled them into compact students: H0-mini, an 86M ViT-B distilled from H-Optimus-0 [3]; GigaPath-Flash, a 22M ViT-S/16 distilled from GigaPath [4]; DistillPath, a 22M ViT-S/16 distilled from teachers including UNI2-h [5]; LiteFM, a 22.5M ViT distilled from Virchow2, H-Optimus-1 and UNI2 [6]; multi-teacher students such as Pathryoshka [7] and OMNI [8]; and edge-sized convolutional students [9]. These studies share two features. All use conventional students, in which every layer has its own weights, so the parameter budget fixes the depth and width available to reproduce the teacher. And all evaluate the students on downstream benchmarks, without measuring how much of the teacher’s representation the student actually retains. Downstream scores can be insensitive to what a student loses, especially on tasks near their ceiling, so they leave open whether a compact student is a faithful copy of its teacher or merely good enough for the benchmarks chosen.

Weight tying in depth offers a different trade-off. A looped transformer applies a small set of blocks repeatedly, so its effective depth is decoupled from its parameter count [10, 11]. Looped and recurrent-depth language models reach the quality of larger untied models with a fraction of the parameters [12, 13], and looped vision transformers have recently been applied to abstract visual reasoning [14] and dense recognition, including a looped backbone distilled from DINOv3 that uses about 28% fewer parameters [15]. In computational pathology, looping has so far been used in a prediction head operating on frozen UNI features [16], not in the tile encoder itself. To our knowledge, no study has distilled a pathology foundation model into a looped encoder.

Here we ask whether looped students retain more of a pathology foundation model per parameter than conventional students at the same training step. We distilled UNI2-h and Prov-GigaPath into looped ViTs with two shared blocks and compared them with untied ViTs matched in parameters or in compute, and with GigaPath-Flash under the same teacher. We measured representation fidelity directly, on held-in kidney tissue and on ovarian tissue that no student saw, and evaluated all students on RCC subtyping and PBRM1 mutation prediction. We find that looped students retain substantially more of their teacher than untied students of the same size, that this advantage grows on the unseen organ, and that all of our students, unlike GigaPath-Flash, keep their teacher’s downstream performance.

## Methods

### TCGA Diagnostic Images

Students were distilled on 945 diagnostic H&E whole-slide images from TCGA-KIRC [17], TCGA-KIRP [18] and TCGA-KICH [19], which together span 55 tissue source sites, downloaded from the NCI Genomic Data Commons [20]. Each slide was tiled into non-overlapping 1024×1024 tiles at 0.5 microns per pixel and stored as WebDataset shards. During training, four random 256×256 crops with at least 10% tissue were drawn online from each 1024×1024 tile, so the students never saw a fixed tile set. To test out-of-distribution fidelity, we used 107 TCGA-OV diagnostic slides prepared the same way [21]. No ovarian slide was used for distillation.

### Foundation Model Teachers

We used two frozen pathology foundation models as teachers. UNI2-h is a ViT-H/14 with 24 transformer blocks, 8 register tokens and 1536-dimensional outputs (681.4M parameters [1]). Prov-GigaPath’s tile encoder is a ViT-g/16 with 40 blocks, no register tokens and 1536-dimensional outputs (1,135.0M parameters as loaded [2]). Both teachers ran in bfloat16 with gradients disabled to reduce memory and time while losses were computed in float32. At 224×224 input, UNI2-h produces 265 tokens (1 class token, 8 registers and 256 patch tokens), and GigaPath produces 197 (1 class token and 196 patch tokens). Each student inherited its teacher’s patch size, register count and token layout, so student and teacher tokens corresponded one to one.

### Student Architectures

The looped students reuse a small number of transformer blocks across several passes (weight tying in depth [10]). Each looped student has two unique blocks, applied 4 and 8 times in sequence, for 12 passes in total. A block consists of multi-head self-attention with QK-normalization, followed by a SwiGLU feed-forward layer (hidden width 8/3 of the model width, rounded up to a multiple of 64 [22]). Weights are shared across passes, but each pass has its own pre-norm LayerNorms, LayerScale vectors (initialized to 0.1) and a learned step embedding added to the block input, so the shared block can behave differently at each depth. Before every pass after the first, the input tokens are added back through a learned scalar gate initialized to zero (input injection [23]). A final LayerNorm and a linear projection map the student’s width to the teacher’s 1536 dimensions.

We compared 2 looped widths against untied ViTs of matched size (Table 1). The untied controls use the same block code with 12 separately parameterized blocks, one per pass, and no input injection. The 2 parameter-matched pairs were Looped-28M with ViT-22M and Looped-58M with ViT-61M. ViT-154M applies 12 passes of a 1024-dimensional block, the same as Looped-28M, and therefore served as the compute-matched control. for the GigaPath teacher, we trained the same 2 architectures under the same recipe (GP-Looped-28M and GP-ViT-22M), the latter matching the size and depth of Prov-GigaPath-Flash (21.7M), a ViT-S/16 that the GigaPath authors distilled from GigaPath [4].

**Table 1:** Students and controls. Each name gives the parameter count in millions; GP- marks students distilled from Prov-GigaPath. Attention heads: 24 (width 1536), 16 (1024), 10 (640) and 6 (384). GigaPath-Flash is a ViT-S/16 (width 384, 12 blocks, 6 heads, no register tokens, SwiGLU feed-forward), as inferred from its released state dict, which loads strictly into this architecture.

| Model | Teacher | Width | Unique blocks | Passes | Parameters (M) | Matched to |
|---|---|---|---|---|---|---|
| Looped-58M | UNI2-h | 1536 | 2 | 12 | 58.1 | ViT-61M (parameters) |
| ViT-61M |  | 640 | 12 | 12 | 61.1 | Looped-58M (parameters) |
| Looped-28M |  | 1024 | 2 | 12 | 27.9 | ViT-22M (parameters); ViT-154M (compute) |
| ViT-22M |  | 384 | 12 | 12 | 22.2 | Looped-28M (parameters) |
| ViT-154M |  | 1024 | 12 | 12 | 154.5 | Looped-28M (compute) |
| GP-Looped-28M | GigaPath | 1024 | 2 | 12 | 28 | GP-ViT-22M, GigaPath-Flash (parameters) |
| GP-ViT-22M |  | 384 | 12 | 12 | 22.3 | GigaPath-Flash (architecture) |
| GigaPath-Flash (released) |  | 384 | 12 | 12 | 21.7 | reference |

We measured inference throughput and peak GPU memory for every model on one NVIDIA L40S at batch size 256 with bfloat16 autocast, using synthetic 224×224 input (Supplementary Table S2).

### Distillation of Foundation Models into Students

All students were distilled online, with the teacher run on every batch. Teacher and student saw the same spatial view of each 256×256 crop: a random resized crop to 224×224 (scale 0.6 - 1.0), random horizontal and vertical flips, and random 90-degree rotations. This shared geometry keeps patch tokens aligned between the two models. The student view additionally received color jitter (brightness, contrast and saturation 0.3, hue 0.1, probability 0.8) and Gaussian blur (kernel 5, sigma 0.1 - 1.5, probability 0.2), so the student learns to reproduce the teacher’s clean-image embedding from a perturbed image.

### The loss combined three terms, computed in float32

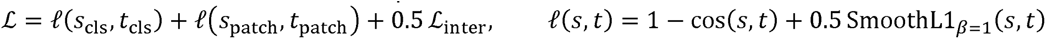

The class-token and patch-token terms match the student’s final 1536-dimensional tokens to the teacher’s. Register tokens were excluded from the loss. The intermediate term aligns the student’s states after passes 4 and 8 with the teacher’s blocks at the same relative depth (UNI2-h blocks 8 and 16; GigaPath blocks 13 and 27). Each tapped student state passes through its own linear projection, and both sides are layer-normalized without affine parameters before a cosine loss on the class and patch tokens. The intermediate projections are discarded after training.

GigaPath’s output tokens are 2 - 2.6 times larger in norm than UNI2-h’s (mean class-token norm 33 vs 17). We kept the recipe unchanged for both teachers. The cosine terms do not depend on scale, but the SmoothL1 term operates more in its linear regime for GigaPath, so it carries somewhat more relative weight in those runs.

Every student was trained for 25,000 steps at an effective batch size of 2,048 crops (51.2M crops in total). We used AdamW (betas 0.9 and 0.95, weight decay 0.05, not applied to biases, normalization and LayerScale parameters, input-injection gates, class and register tokens, or position and step embeddings) with a peak learning rate of 3e-4, 1,000 linear warmup steps from 3e-6, and cosine decay to 1e-6. Gradients were clipped at a norm of 1.0, and the forward passes used bfloat16 autocast. Training ran on 2 - 4 nodes with 4 NVIDIA L40S GPUs each, using data-parallel training with gradient accumulation. Each student was trained with seed 0, and Looped-28M and ViT-22M were trained a second time with seed 1 and evaluated in the same way.

Representation Fidelity of Teachers in Students

We measured how much of the teacher’s representation each student preserves on fixed, seeded crop sets, with identical pixels for every model. The kidney set contains 15,066 crops of 256×256 (up to 16 per slide, 942 slides), drawn independently of training from the same slides the students were distilled on, so it measures in-distribution fidelity. The ovary set contains 6,848 crops (64 per slide, 107 slides) from an organ none of our students saw during distillation. All models used the same evaluation transform (bilinear resize from 256×256 to 224×224, ImageNet normalization), and we analyzed the final class-token embedding in the teacher’s 1536-dimensional space.

We designated two primary metrics for measuring how much of the teacher can be recovered from the student. Direct R^2^ compares the student’s projected class token with the teacher’s without any fitting (1 minus residual over total sum of squares, pooled over dimensions). Ridge R^2^ (student to teacher) fits a ridge regression from student to teacher embeddings with 5-fold cross-validation grouped by slide, with the penalty chosen on an inner grouped split, and reports the out-of-fold R^2^. Because it allows any linear map, it also covers students that encode the teacher’s information in a rotated or rescaled form.

We report four secondary metrics: linear centered kernel alignment (CKA) [24], which compares the similarity structure of two embeddings and ranges from 0 to 1, ridge R^2^ in the reverse direction (teacher to student), the Jaccard overlap of each crop’s 20 nearest cosine neighbors in student and teacher space, and a variant of the effective rank of each embedding that uses the eigenvalues of the embedding covariance in place of singular values (exponential of the entropy of the normalized covariance spectrum [25]). Teacher-to-student ridge rewards a student for being a low-rank projection of the teacher, so it is not a measure of retained information. CKA saturates in distribution (0.975 - 0.990 for every UNI2-h student on kidney), so it cannot separate the students there. For students that share the teacher’s token space, we also computed direct R^2^ on patch tokens. As a ceiling, we compared each teacher with itself on a view perturbed by the student’s color and blur augmentation. For comparisons with Prov-GigaPath-Flash, whose output is 384-dimensional and not in GigaPath’s space, only the fitted and geometry-based metrics (ridge, CKA and neighbor overlap) apply.

In addition to the class token, we evaluated the mean of the final patch tokens, excluding the class and register tokens, which several pathology foundation models concatenate with the class token to form the tile embedding [26]. For each student, we computed direct and ridge R^2^ between its mean patch token and that of its teacher, using the same crops and grouped folds as for the class token. To quantify how much of the mean patch token is already contained in the class token, we fit grouped, cross-validated ridge regressions between the two within each model, in both directions.

To quantify uncertainty, we used a slide-level bootstrap with 1,000 replicates that resampled slides with replacement and took all crops of each drawn slide. Differences between students were computed on the same resampled slides (paired contrasts), and we report the percentile 95% confidence interval of each difference. Ridge contrasts reuse the out-of-fold predictions from the full fit, so their intervals reflect sampling of evaluation slides rather than refitting. Because CKA is biased upward when rows are duplicated, CKA replicates were shifted by their mean bias before taking percentiles. Bootstrap p-values have a floor of 0.001 at 1,000 replicates. Given the large number of crops, we report effect sizes with their intervals, and we treat differences below about 0.005 as equivalent. These intervals cover the sampling of evaluation slides, not variation between training runs.

### Downstream Benchmarks

We evaluated the students on a frozen-feature benchmark on the TCGA kidney cohort, with the same tiles, splits and code for every model. Each model encoded up to 2,000 tiles per slide from a frozen per-slide subset, capturing both the patch tokens and the [CLS] tokens. We then trained four aggregators on the tile features: a linear probe on mean-pooled features, a linear probe on top-k pooled features, CLAM-SB [27] and ABMIL [28]. The tasks were 3-class RCC subtyping (KIRC, KIRP, KICH) and PBRM1 mutation status within KIRC. Subtype labels were the TCGA project of each case. PBRM1 status came from TCGA somatic mutation calls exported from cBioPortal [29, 30] (Kidney Renal Clear Cell Carcinoma, TCGA PanCancer Atlas study). A case was labeled mutated if it had any PBRM1 mutation call (missense, truncating, splice or in-frame) and wild type otherwise. Copy-number and structural variants were not used, and cases without mutation profiling were excluded, leaving 486 KIRC cases (140 mutated, 346 wild type). Both used 10 repeats of 5-fold cross-validation grouped by case and stratified by label (50 folds), with fold assignments identical for every model. Each student was compared with its own teacher, and selected students with each other, using the Nadeau-Bengio corrected resampled t-test [31], with Holm correction across the four aggregators within each comparison. The primary metric was macro-F1 for subtyping and AUC for PBRM1, with macro-AUC and balanced accuracy as secondary metrics. Because the students were distilled without labels on the same slides that make up the test folds, these benchmarks are transductive with respect to the unlabeled images.

## Results

### Representation Fidelity

#### Looped students retain more of the teacher per parameter

Looped students retained more of UNI2-h than untied students with similar numbers of parameters on the kidney crops (Table 2). Looped-28M recovered more of the teacher’s class embedding than ViT-22M (direct R^2^ 0.763 vs 0.645; paired difference 0.118, 95% CI 0.117 - 0.120), and Looped-58M outperformed ViT-61M (direct R^2^ 0.805 vs 0.751; paired difference 0.054, 95% CI 0.053 - 0.055). Ridge regression from student to teacher showed the same ordering, with Looped-58M exceeding ViT-61M by 0.035 (Supplementary Table S1). Notably, Looped-28M differed from ViT-61M by only 0.002 in ridge R^2^ despite having less than half its parameters, and both looped students sat above the line connecting the untied students on a log-parameter axis (Figure 2). These differences were robust to retraining. With a second seed, direct R^2^ for the class token changed by at most 0.003 for Looped-28M and ViT-22M on either organ, and the gap between them was 0.118 and 0.119 on kidney and 0.182 with both seeds on ovary.

**Figure 1:**
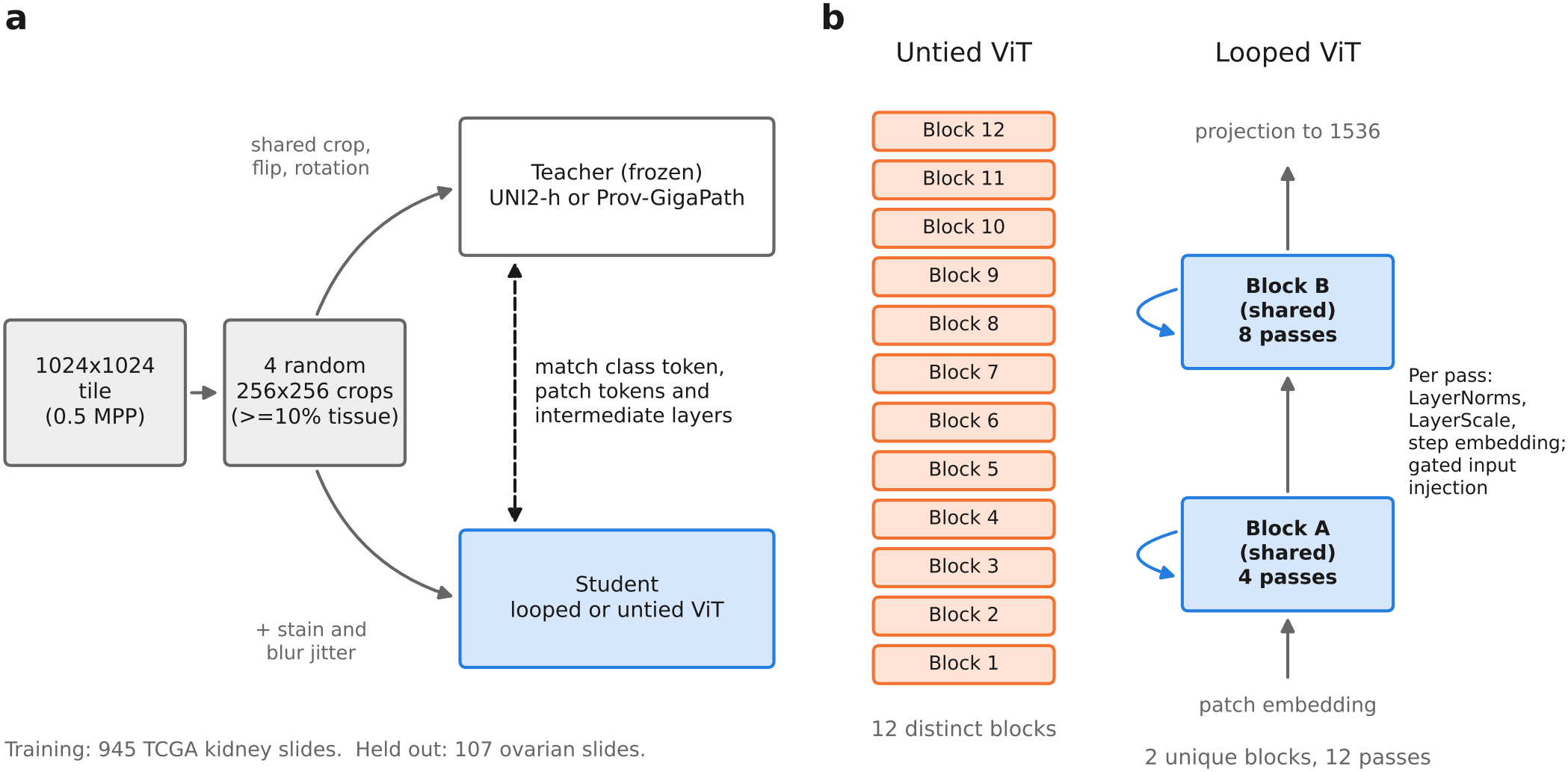
Study design. (a) Each student was distilled online from a frozen teacher. Random 256×256 crops were drawn from 1024×1024 kidney tiles. Teacher and student saw the same crop, flip and rotation, and only the student’s view received stain and blur jitter. The student matched the teacher’s class token, patch tokens and intermediate layers. (b) An untied ViT has 12 distinct blocks. A looped ViT applies 2 shared blocks 4 and 8 times, with per-pass LayerNorms, LayerScale and step embeddings and gated input injection.

**Figure 2:**
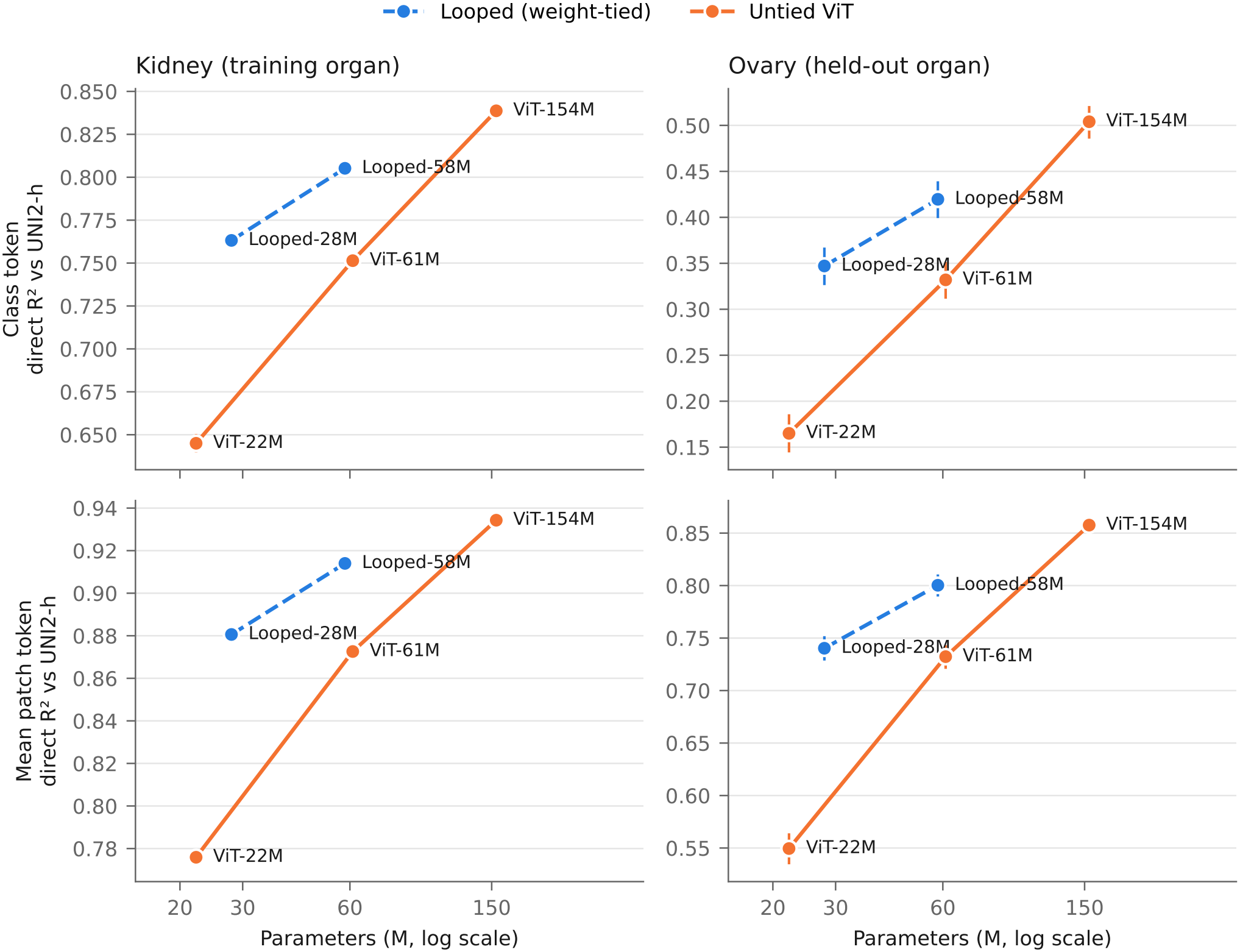
Fidelity to UNI2-h versus parameter count. Direct R^2^ between each student’s embedding and UNI2-h’s, for the class token (top) and the mean patch token (bottom), on kidney (training organ, left) and ovary (held-out organ, right). Looped students are shown in blue and untied students in orange, with lines joining students of the same type. Error bars are slide-level bootstrap 95% confidence intervals (1,000 replicates).

**Table 2:** Fidelity of the UNI2-h students. Direct R^2 compares the student’s class token with that of UNI2-h without fitting; ridge R^2 is the out-of-fold fit from student to teacher; patch R^2 is direct R^2 on patch tokens. Kidney, 15,066 crops from 942 slides; ovary, 6,848 crops from 107 slides.

| Model | Kidney direct R<sup>2</sup> | Kidney ridge R<sup>2</sup> | Ovary direct R<sup>2</sup> | Ovary ridge R<sup>2</sup> | Kidney patch R<sup>2</sup> | Ovary patch R<sup>2</sup> |
|---|---|---|---|---|---|---|
| ViT-154M | 0.839 | 0.834 | 0.504 | 0.642 | 0.848 | 0.793 |
| ViT-61M | 0.751 | 0.757 | 0.332 | 0.54 | 0.751 | 0.663 |
| Looped-58M | 0.805 | 0.791 | 0.42 | 0.589 | 0.802 | 0.725 |
| Looped-28M | 0.763 | 0.755 | 0.347 | 0.542 | 0.751 | 0.661 |
| ViT-22M | 0.645 | 0.662 | 0.165 | 0.415 | 0.617 | 0.502 |

In contrast, looping did not improve fidelity when compute was matched. ViT-154M, which applies the same 12 passes of a 1024-dimensional block as Looped-28M with untied weights, retained more of the teacher than either looped student (direct R^2^ 0.839 vs 0.763 for Looped-28M and 0.805 for Looped-58M). Looping therefore trades compute for parameters, as a looped student performs as many block applications per image as an untied network of the same width while storing far fewer weights. Consistent with this, Looped-58M encoded 430 tiles/s on a single L40S, faster than UNI2-h (311 tiles/s) but slower than the parameter-matched ViT-61M (1,377 tiles/s; Supplementary Table S2).

The secondary metrics agreed with the primary metrics except where we expected them to diverge (Supplementary Tables S1a and S1b). On kidney, Looped-58M exceeded ViT-61M in centered cosine similarity (+0.033) and nearest-neighbor overlap (+0.015). However, CKA ranged from 0.975 (ViT-22M) to 0.990 (ViT-154M) and did not separate the students (Looped-58M minus ViT-61M, −0.0008). Teacher-to-student ridge regression favored ViT-61M (−0.026) and placed the weakest student, ViT-22M, level with ViT-154M (0.902 for both), consistent with this metric rewarding students that are low-rank projections of the teacher.

#### The ranking was stable during training

Across checkpoints at 10,000, 15,000, 20,000 and 25,000 steps, the ordering of the students on the kidney set did not change (Supplementary Figure S1). Notably, the gap between Looped-28M and its parameter-matched control ViT-22M widened with training (direct R^2^ difference 0.106 at 10,000 steps and 0.118 at 25,000 steps), whereas the gap between ViT-154M and

Looped-28M narrowed slightly (0.084 and 0.076, respectively). All students gained less than 0.005 between 20,000 and 25,000 steps. Because this flattening partly reflects the end of the cosine learning-rate schedule, we do not take it as evidence that training had converged. The advantage grows on an unseen organ

On ovarian slides, which no student saw during distillation, class-token fidelity fell sharply for every student (Table 2). Direct R^2^ dropped from 0.805 to 0.420 for Looped-58M and from 0.645 to 0.165 for ViT-22M, whereas patch-token fidelity was better preserved (0.725 and 0.502, respectively). These results suggest that local morphology transferred to the new organ, while the global class-token summary of the teacher was largely specific to the training organ.

The advantage of the looped students widened out of distribution. Looped-28M exceeded ViT-22M by 0.182 in direct R^2^ (95% CI 0.176 - 0.188) and by 0.127 in ridge R^2^, roughly double the in-distribution gap. Similarly, Looped-58M exceeded ViT-61M in direct R^2^ (difference 0.088; 95% CI 0.085 - 0.090) and ridge R^2^ (difference 0.049; 95% CI 0.047 - 0.051), with higher CKA (0.857 vs 0.838) and nearest-neighbor overlap (0.490 vs 0.461). Notably, Looped-28M again differed from ViT-61M by only 0.002 in ridge R^2^ (95% CI 0.0003 - 0.003) and 0.015 in direct R^2^, despite having 46% of its parameters. The compute-matched ViT-154M remained ahead of Looped-28M (direct R^2^ difference 0.157).

#### Same-teacher comparison with Prov-GigaPath-Flash

To compare with GigaPath-Flash without the confound of teacher choice, we distilled GigaPath into a looped student and a ViT-S of the same size as Flash using our recipe (Table 3). On kidney, both of our students exceeded Flash in ridge R^2^ to GigaPath (0.754 for GP-Looped-28M and 0.673 for GP-ViT-22M vs 0.544), and GP-ViT-22M also exceeded Flash in CKA (0.972 vs 0.827) and nearest-neighbor overlap (0.489 vs 0.367). Because our students were distilled on these kidney slides and Flash was not, this comparison favors our recipe in distribution rather than looping itself.

**Table 3:** Same-teacher comparison against Prov-GigaPath. Ridge R^2^ is the out-of-fold fit from student to GigaPath; kNN is the Jaccard overlap of the 20 nearest neighbors.

| Model | Kidney ridge R<sup>2</sup> | Kidney CKA | Kidney kNN | Ovary ridge R<sup>2</sup> | Ovary CKA | Ovary kNN |
|---|---|---|---|---|---|---|
| GP-Looped-28M | 0.754 | 0.978 | 0.553 | 0.598 | 0.905 | 0.493 |
| GP-ViT-22M | 0.673 | 0.972 | 0.489 | 0.494 | 0.864 | 0.415 |
| GigaPath-Flash | 0.544 | 0.827 | 0.367 | 0.491 | 0.839 | 0.473 |

On ovary, where our students no longer benefited from having been distilled on the evaluation slides, the advantage of the untied student disappeared. Ridge R^2^ for GP-ViT-22M and Flash did not differ significantly (0.494 vs 0.491; difference 0.003, 95% CI −0.002 - 0.008; P = 0.22), and Flash had higher nearest-neighbor overlap (difference −0.059). In contrast, GP-Looped-28M remained ahead of Flash in ridge R^2^ (0.598 vs 0.491; difference 0.107, 95% CI 0.103 - 0.111) and CKA (0.905 vs 0.839; difference 0.066), with similar nearest-neighbor overlap (0.493 vs 0.473). Together, these results show that at a parameter count close to that of Flash, only the looped student retained more of GigaPath on an organ outside our training data.

GigaPath students fitted patch tokens less well than class tokens (kidney patch R^2^ 0.652 and 0.516 for GP-Looped-28M and GP-ViT-22M, respectively), whereas UNI2-h students fitted both about equally. One possible explanation, which we did not test, is that GigaPath has no register tokens, so high-norm artifact tokens may remain among its patch outputs [32].

#### The looped advantage holds for the mean patch token

In both teachers, the mean patch token carried information that was not contained in the class token. Ridge regression from the class token explained only part of the variance of the mean patch token (R^2^ 0.786 and 0.779 for UNI2-h and GigaPath on kidney, and 0.767 and 0.747 on ovary, respectively), and the reverse direction explained less (0.587 and 0.636 on kidney). In contrast, the students coupled the two more tightly (R^2^ 0.846 - 0.904 from class token to mean patch token on kidney), as did GigaPath-Flash (0.852).

Students reproduced the mean patch token of their teacher more faithfully than the class token, and its fidelity dropped far less on the held-out organ (Figure 2). For Looped-58M, direct R^2^ for the mean patch token was 0.914 on kidney and 0.800 on ovary, compared with 0.805 and 0.420 for the class token. Notably, the looped advantage held for this second readout. Looped-58M exceeded ViT-61M by 0.041 (95% CI, 0.041 - 0.042) on kidney and 0.068 (95% CI, 0.066 - 0.070) on ovary, and Looped-28M exceeded ViT-22M by 0.105 (95% CI, 0.103 - 0.106) and 0.191 (95% CI, 0.186 - 0.196), respectively (all P < 0.001). Looped-28M and ViT-61M again differed by less than 0.012 in either direction (direct R^2^ 0.881 vs 0.873 on kidney and 0.740 vs 0.732 on ovary; ridge R^2^ 0.898 vs 0.906 and 0.826 vs 0.838). Against GigaPath, ridge R^2^ for the mean patch token on kidney and ovary was 0.848 and 0.786 for GP-Looped-28M, 0.776 and 0.687 for GP-ViT-22M, and 0.713 and 0.705 for GigaPath-Flash, respectively (Figure 3). As with the class token, only the looped student remained ahead of Flash on ovary (difference 0.081; 95% CI, 0.077 - 0.084), whereas GP-ViT-22M fell slightly below it (difference −0.018; 95% CI, - 0.023 - −0.014).

**Figure 3:**
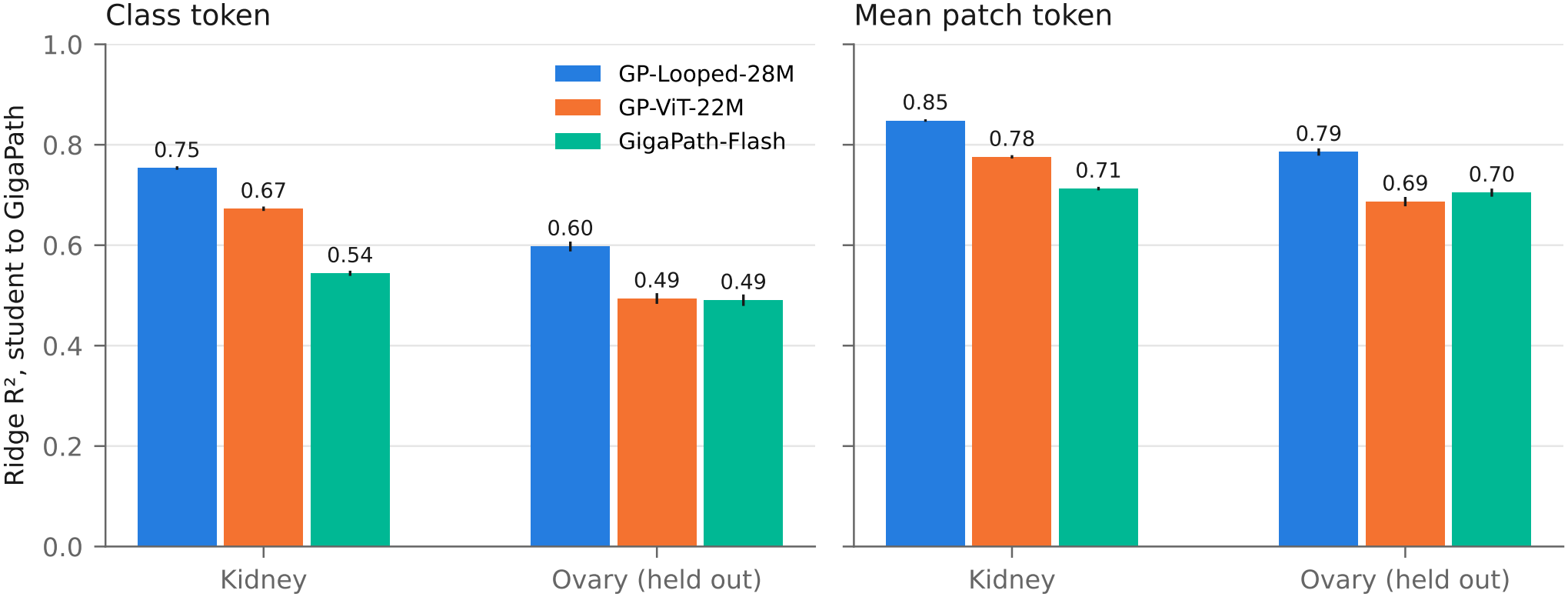
Same-teacher comparison with GigaPath-Flash. Ridge R^2^ from each model’s embedding to Prov-GigaPath’s (5-fold cross-validation grouped by slide), for the class token and the mean patch token on kidney and ovary. Error bars are slide-level bootstrap 95% confidence intervals.

**Figure 4:**
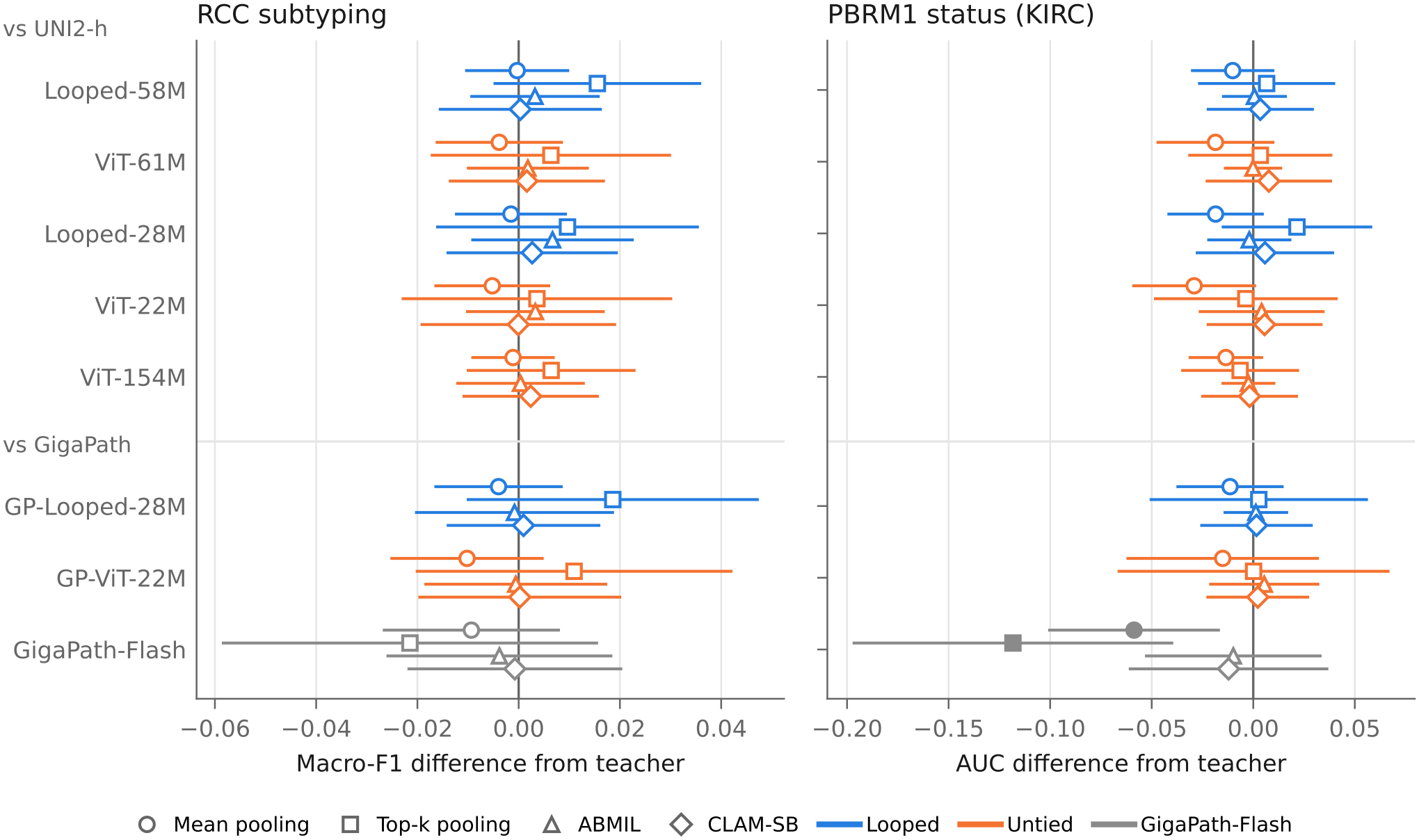
Downstream performance of each student relative to its own teacher, using class-token features. Points show the mean difference over 50 folds, and lines show Nadeau-Bengio corrected 95% confidence intervals. Filled markers indicate Holm-adjusted P < 0.05 across the 4 aggregators within each comparison.

## Downstream Benchmarks

### Every student kept its teacher’s downstream performance

None of the UNI2-h students differed significantly from UNI2-h on either task with any of the 4 aggregators (Table 4). For 3-class RCC subtyping with mean pooling, ABMIL and CLAM-SB, macro-F1 ranged from 0.940 (ViT-22M, mean pooling) to 0.950 (Looped-28M, ABMIL) for the students, compared with 0.944 - 0.946 for UNI2-h. For PBRM1 status in KIRC, AUC ranged from 0.632 (ViT-22M, mean pooling) to 0.690 (Looped-28M, top-k pooling), compared with 0.655 - 0.668 for UNI2-h. The GigaPath students likewise did not differ significantly from GigaPath on either task, with one exception: GP-ViT-22M with mean pooling had a slightly lower subtyping macro-AUC (difference −0.004; Holm-adjusted P = 0.013).

**Table 4:** Downstream performance, mean over 50 folds (10 repeats of 5-fold cross-validation, grouped by case). Fold-level SD is 0.016 - 0.030 for subtype macro-F1 and 0.037 - 0.062 for PBRM1 AUC.

|  | Subtype macro-F1 |  |  |  | PBRM1 AUC |  |  |  |
| Model | Mean | Top-k | ABMIL | CLAM-SB | Mean | Top-k | ABMIL | CLAM-SB |
|---|---|---|---|---|---|---|---|---|
| UNI2-h | 0.946 | 0.900 | 0.944 | 0.945 | 0.661 | 0.668 | 0.655 | 0.656 |
| Looped-58M | 0.945 | 0.916 | 0.947 | 0.945 | 0.651 | 0.675 | 0.656 | 0.659 |
| ViT-61M | 0.942 | 0.907 | 0.946 | 0.947 | 0.643 | 0.672 | 0.655 | 0.663 |
| Looped-28M | 0.944 | 0.910 | 0.950 | 0.948 | 0.643 | 0.690 | 0.653 | 0.662 |
| ViT-22M | 0.940 | 0.904 | 0.947 | 0.945 | 0.632 | 0.665 | 0.659 | 0.661 |
| ViT-154M | 0.945 | 0.907 | 0.944 | 0.947 | 0.648 | 0.662 | 0.653 | 0.654 |
| GigaPath | 0.928 | 0.893 | 0.924 | 0.925 | 0.631 | 0.651 | 0.603 | 0.600 |
| GP-Looped-28M | 0.924 | 0.912 | 0.923 | 0.926 | 0.619 | 0.654 | 0.604 | 0.601 |
| GP-ViT-22M | 0.917 | 0.904 | 0.923 | 0.925 | 0.616 | 0.652 | 0.608 | 0.602 |
| GigaPath-Flash | 0.918 | 0.872 | 0.920 | 0.924 | 0.572 | 0.533 | 0.593 | 0.588 |

Adding the mean patch token did not improve downstream performance (Supplementary Tables S3 and S4). Concatenating it with the class token did not differ significantly from the class token alone for any model, task or aggregator (macro-F1 differences −0.045 - 0.003; PBRM1 AUC differences −0.046 - 0.024). Used alone, the mean patch token performed worse than the class token, most clearly with top-k pooling, where subtyping macro-F1 fell by 0.059 - 0.156 (Holm-adjusted P < 0.05 for every model except GigaPath-Flash). With either embedding, no student differed significantly from its own teacher, and Looped-28M and Looped-58M did not differ significantly from their parameter-matched untied students. In contrast, with the concatenated embedding and top-k pooling, both GigaPath students outperformed GigaPath-Flash on subtyping (macro-F1 +0.064 and +0.068 for GP-Looped-28M and GP-ViT-22M, respectively), and GP-ViT-22M also on PBRM1 (AUC +0.079).

However, the downstream benchmarks did not separate the looped students from their parameter-matched untied controls. Looped-58M and ViT-61M, Looped-28M and ViT-22M, and Looped-28M and ViT-61M did not differ significantly on either task with any aggregator (all Holm-adjusted P > 0.2), nor did ViT-154M and Looped-28M (smallest Holm-adjusted P = 0.16, PBRM1 with top-k pooling, where Looped-28M scored higher). Subtyping was close to its ceiling on these features (macro-AUC 0.979 - 0.994 for every UNI2-h-derived model), and PBRM1 prediction was noisy (fold-level SD of AUC approximately 0.05), so neither task could resolve the fidelity differences of 0.05 - 0.18 in R^2^ that we observed. Together, the downstream results show that the compact students kept the task performance of their teacher, not that looping improved it.

### GigaPath-Flash lost PBRM1 signal that our students kept

GigaPath-Flash was the only student that fell below its teacher. On PBRM1, its AUC was lower than that of GigaPath with mean pooling (0.572 vs 0.631; difference −0.059; Holm-adjusted P = 0.020) and with top-k pooling (0.533 vs 0.651; difference −0.118; P = 0.015). Notably, both of our GigaPath students exceeded Flash with top-k pooling (GP-Looped-28M, +0.121, P = 0.002; GP-ViT-22M, +0.119, P = 0.008), and GP-Looped-28M also exceeded Flash in top-k subtyping (macro-F1 +0.040, P = 0.027; macro-AUC +0.012, P = 0.026). Because GP-ViT-22M performed as well as GP-Looped-28M against Flash, these differences reflect our in-domain distillation rather than looping. These comparisons are also transductive, as our students saw the unlabeled test slides during distillation and Flash did not.

### Few-label probes

To test whether the students differed when labels were scarce, we repeated the linear probes with 4, 8, 16, 32 and 64 training cases per class drawn within each of the 50 training folds (5 draws per fold and size, with identical cases for every model) and evaluated each probe on the full held-out fold. With the full training fold, these probes reproduced the main benchmark (e.g., UNI2-h subtyping macro-AUC 0.990 with mean pooling and PBRM1 AUC 0.661).

With mean pooling, the UNI2-h students performed nearly identically to one another and to UNI2-h at every label budget. With 4 cases per class, subtyping macro-AUC ranged from 0.959 to 0.960 for all 5 students and the teacher, and PBRM1 AUC ranged from 0.533 to 0.535. Across 4 - 64 cases per class, looped and parameter-matched untied students differed by at most 0.003 in subtyping macro-AUC and 0.009 in PBRM1 AUC. Notably, with top-k pooling and few labels, every UNI2-h student exceeded UNI2-h in subtyping (macro-AUC +0.021 - 0.028 at 4 cases per class; Holm-adjusted P < 0.05), an advantage that shrank to 0.000 - 0.003 with the full training fold. Because the untied students showed the same gain, it likely reflects distillation itself, possibly the student-only stain and blur augmentation, rather than looping.

In contrast, GigaPath-Flash degraded more than any other model when labels were scarce. With top-k pooling and 4 cases per class, its subtyping macro-AUC was 0.842, compared with 0.904 for GigaPath (difference −0.062; Holm-adjusted P < 0.05) and 0.946 for GP-Looped-28M. With top-k pooling, both of our GigaPath students exceeded Flash in subtyping at every budget from 4 to 64 cases per class (differences 0.018 - 0.107; Holm-adjusted P < 0.05). Similar to the full-data benchmark, GP-ViT-22M performed as well as GP-Looped-28M, indicating that this advantage reflects the recipe rather than looping.

## Discussion

In this study, we show that looped students distilled from pathology foundation models retain more of their teacher per parameter than conventional students. At matched parameter counts, looped students distilled from UNI2-h reproduced the class embedding of the teacher more faithfully than untied ViTs, and the smaller looped student retained about as much of the teacher as an untied student with more than twice its parameters at the same number of training steps. The advantage held for the mean patch token, was stable across checkpoints and with a second seed, and roughly doubled on ovarian tissue that no student saw during distillation. Against the same teacher, only the looped student retained more of Prov-GigaPath than GigaPath-Flash on ovary. All of our students matched their teachers on RCC subtyping and PBRM1 mutation prediction, whereas GigaPath-Flash lost PBRM1 signal. The gain was in parameters rather than compute, as an untied student matched in compute remained the most faithful.

Compact students distilled from pathology foundation models are usually judged by their performance on a small number of downstream tasks [3–9], which leaves open how much of the teacher they actually retain. Recent work has reduced the size of these students through distillation from one or several teachers [3–9], including nested embeddings that can be truncated after training [7], but has largely kept conventional architectures in which every layer has its own weights. We instead asked whether reusing a small set of transformer blocks across depth (looping) allows a student with a fixed parameter budget to capture more of a frontier pathology foundation model than a conventional student of the same size. Unlike the earlier use of looping in pathology, where a looped transformer aggregated spatial context on top of frozen tile features [16], here looping is applied within the tile encoder itself. To answer this question, we measured fidelity directly, comparing the embedding of each student with that of its teacher on identical crops rather than inferring it from task performance, and we did so both on the organ used for distillation (kidney) and on an organ that no student saw (ovary). Together, our results indicate that, at a fixed parameter count, how parameters are arranged across depth affects how much of a foundation model a student can retain, and that looping is a simple architectural choice that shifts this balance in favor of the student.

One explanation for this advantage is that looping changes where a student spends its parameters. An untied ViT with 12 distinct blocks must divide its budget across depth, so at 22M or 61M parameters each block is narrow (384 or 640 dimensions). A looped student instead spends its budget on 2 wide blocks (1024 or 1536 dimensions) and applies them 12 times, so every pass operates at a width closer to that of the teacher, whose embedding is 1536-dimensional. In this view, the depth of the teacher is approximated by repeated refinement with a shared transformation, an idea that underlies Universal Transformers and ALBERT [10, 11] and that has since been used for iterative algorithms and latent reasoning in looped and recurrent-depth language models [13, 23] and, more recently, in vision models for visual reasoning, dense recognition and histology [14–16]. The per-pass LayerNorms, LayerScale and step embeddings, together with the gated re-injection of the input tokens, give each pass the freedom to play a different role while keeping the number of shared weights small. The widening of the looped advantage on ovary is consistent with this line of thinking. A shared block that is applied at every depth cannot specialize each layer to the kidney training data, which may act as a form of regularization and favor a transformation that transfers to unseen tissue. In contrast, an untied student can dedicate individual layers to features specific to the training organ, which would help in distribution and hurt out of distribution. We did not test this mechanism directly, and because the width and depth of our students were not varied independently, we cannot separate the contribution of width from that of weight sharing itself.

Ablations that hold width fixed while varying the number of shared blocks, or that remove input injection, would help to resolve this.

The gain from looping is in parameters and not compute. A looped student performs the same number of block applications as an untied network of its width, and the compute-matched ViT-154M, which has 5.5 times the parameters of Looped-28M, was more faithful than either looped student on both organs. Looped students were also only modestly faster than their teachers and slower than untied students with the same number of parameters (Supplementary Table S2). This mirrors the motivation for looped and recurrent-depth language models, in which weight sharing is used to reduce memory and parameter count rather than inference cost [12, 13]. For pathology, a smaller parameter footprint matters where model weights must be stored, transferred or fine-tuned under memory constraints, for example when an encoder is adapted end to end to a new task or deployed on hardware with limited memory. It matters less where the goal is to reduce the cost of encoding the many thousands of tiles in a whole-slide image, which is dominated by compute. Because a looped student applies the same blocks at every pass, it may be possible to stop early on easy tiles and reduce compute for a small loss of fidelity, as explored for recurrent-depth language models [13]. We did not evaluate early exit here and leave it to future work. Looping is therefore complementary to the approaches taken by other compact pathology encoders, which reduce compute by shrinking the student [4–9], and the two could be combined.

Our same-teacher comparison with GigaPath-Flash separates two effects. Distilling GigaPath into an untied ViT-S with our recipe already exceeded Flash on kidney (ridge R² 0.673 vs 0.544), but this advantage disappeared on ovary, suggesting that it reflects in-domain online distillation rather than a better compact architecture. Only the looped student retained a clear margin out of distribution. The comparison also shows what a direct measure of fidelity adds. Flash was evaluated on 2 slide-level benchmarks through its own slide encoder, on which it reached 97% of the average score of GigaPath [4], but the fidelity of its tile embedding to that of GigaPath was not reported. In our analysis, Flash retained less of GigaPath than either of our students of similar size on kidney, and on PBRM1 prediction it was the only student that fell significantly below its teacher, with the largest drop under top-k pooling (AUC 0.533 vs 0.651). It also degraded more than any other model when labels were scarce. These results suggest that a compact student can match its teacher on a few benchmarks while losing information that other tasks depend on, and that fidelity to the teacher is a useful complement to the downstream benchmarks by which compact pathology encoders are usually compared [3, 5–9]. Still, the comparison with Flash is imperfect. Flash was trained with a DINOv2-style self-distillation objective on a real-world cohort from Providence whose organ composition was not reported [4], whereas our students were distilled on the same kidney slides that make up the kidney evaluation set and the downstream test folds. Both of our students were matched to the teacher and depth of Flash and, for GP-ViT-22M, to its architecture, so the remaining differences lie in the training objective and data.

The downstream benchmarks did not separate looped students from untied students, and we do not interpret this as evidence against the fidelity results. Subtyping was close to its ceiling with every UNI2-h-derived model (macro-AUC 0.979 - 0.994), so differences in retained information had little room to appear, and PBRM1 prediction varied widely across folds (fold-level SD of AUC approximately 0.05), which was larger than most differences between models. Both tasks were also transductive, as the students were distilled without labels on the same slides that make up the test folds, which likely favored every student equally. Notably, with top-k pooling and few labels, every UNI2-h student exceeded UNI2-h in subtyping, an advantage that shrank with the full training fold. Because the untied students showed the same gain, this likely reflects distillation itself, possibly the student-only stain and blur augmentation, rather than looping. Taken together, the downstream results show that compact students, looped or untied, kept the task performance of their teacher on these tasks, and that a fidelity analysis can reveal differences between students that standard benchmarks miss. Tasks that depend on finer morphological detail, harder mutation targets, survival prediction or external cohorts may be needed to show whether the extra information retained by looped students translates into better predictions.

The drop in class-token fidelity on ovary, alongside better preserved patch tokens, suggests that single-organ students learn the local features of the teacher but only part of its global summary. On kidney, UNI2-h students reproduced the class token and the patch tokens of their teacher about equally well, whereas on ovary the class token degraded most, with direct R² of 0.347 - 0.420 for the looped students compared with 0.740 - 0.800 for the mean patch token. A possible reason is that the class token summarizes a whole crop in terms of the tissue the student was trained on, whereas patch tokens describe local texture, nuclei and stroma that are shared across organs. In both teachers, the mean patch token also carried information that the class token did not, which is the rationale for embeddings that concatenate the two, as in Midnight [26]. Such embeddings may transfer better to unseen tissue when the student is distilled on a narrow domain. On kidney, however, the concatenated embedding did not improve subtyping or PBRM1 prediction for any model, and the mean patch token alone performed worse than the class token, especially with top-k pooling, so whether the extra information in the patch mean helps on other organs or tasks remains to be tested. The loss of class-token fidelity on ovary may also reflect the narrow morphological range of a single training organ. Distilling on pan-cancer data, as planned for the next version of this work, will test whether the looped advantage holds, or narrows, when the students see more of the training distribution of the teacher, and whether a broader training set closes the gap between class and patch tokens out of distribution.

While the fidelity of looped student models to their training teachers is exciting and promising, this study has several limitations. Our bootstrap intervals reflect sampling of the evaluation slides rather than training variance, and only Looped-28M and ViT-22M were trained with a second seed. For these 2 students, the second seed changed direct R^2^ by at most 0.003 for the class token and 0.008 for the mean patch token on either organ, far less than the gap between them (0.118 and 0.182 for the class token on kidney and ovary, respectively, with both seeds). The other students rest on a single seed, so smaller differences, such as that between Looped-28M and ViT-61M, could shift with retraining (albeit a small amount based on the models trained on separate seeds). All students were distilled on kidney alone, and ovary was the only held-out organ we tested. Students were trained for 25,000 steps, and although the ranking was stable from 10,000 steps, we did not test longer schedules. The downstream benchmarks are transductive, as the students were distilled without labels on the same slides that make up the test folds. The untied reference rests on 3 models (22M, 61M and 154M parameters) at a single depth. We did not retune the loss for GigaPath, whose outputs have 2 - 2.6 times larger norms than those of UNI2-h. Finally, looping did not reduce compute, as looped students were only modestly faster than their teachers and slower than untied students with the same number of parameters.

Looping is a simple way to make compact pathology encoders retain more of their teacher. At matched parameter counts, looped students distilled from UNI2-h and Prov-GigaPath reproduced the embedding of their teacher more faithfully than conventional students, the advantage grew on an organ that no student saw, and only the looped student retained more of GigaPath than GigaPath-Flash out of distribution. All of our students kept the downstream performance of their teachers on RCC subtyping and PBRM1 prediction. Because these gains are in parameters rather than compute, looping is best suited to settings where model size, rather than inference cost, is the constraint, and it can be combined with other approaches to compact pathology encoders. We also suggest that direct measures of fidelity to the teacher be reported alongside downstream benchmarks when compact pathology encoders are compared.

## Acknowledgements

Support was provided by the Cancer Center Support Grant at the H. Lee Moffitt Cancer Center and Research Institute, an NCI-Designated Comprehensive Cancer Center (P30 CA076292). Use of Claude (Anthropic) was provided through the MIT - Anthropic AI for Science Study under protocol number 2607002095, approved by MIT’s Committee on the Use of Humans as Experimental Subjects (COUHES).

## Code and data availability

Training, distillation, and evaluation code will be released at https://github.com/ACSoupir/Pathology_ViT. Student checkpoints will be released subject to the license terms of the teacher models (CC-BY-NC-ND 4.0 for UNI2-h and Apache-2.0 for Prov-GigaPath). TCGA slides are available from the NCI Genomic Data Commons.

## Use of generative AI

Claude (Anthropic), a large language model, was used for writing and revising code for distillation, fidelity evaluation, bootstrap analysis and figures. Claude assisted with summarizing results, searching literature, and with drafting and editing manuscript text. The author designed the study, ran all training and evaluation jobs, checked every reported value against the result files, verified each reference, and reviewed and edited all text.

---

**Supplementary Figure S1:**
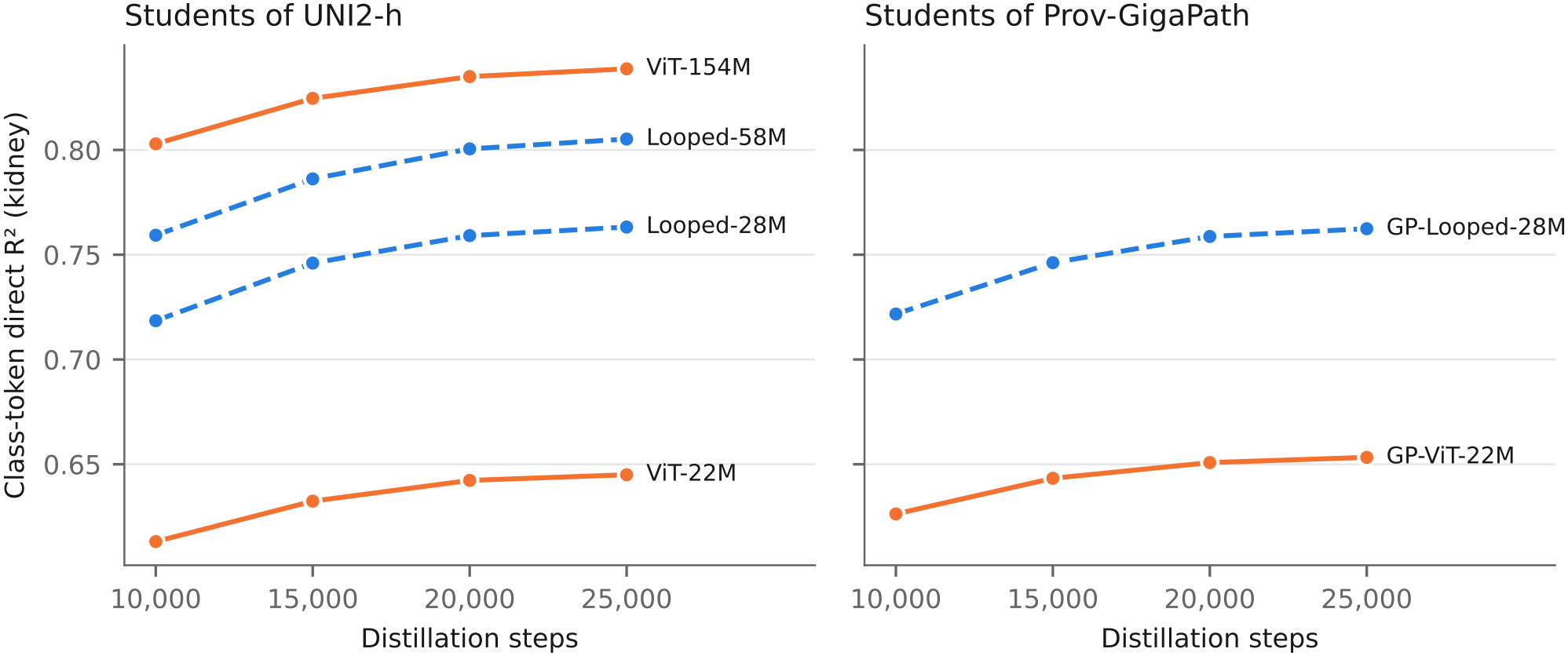
Class-token direct R^2^ on kidney at 10,000, 15,000, 20,000 and 25,000 distillation steps, for the students of UNI2-h (left) and Prov-GigaPath (right).

**Supplementary Tables:** Table S1a, fidelity metrics with slide-level bootstrap 95% confidence intervals; Table S1b, paired bootstrap contrasts; Table S2, throughput and peak memory per model; Table S3, downstream performance by tile feature (class token, mean patch token and their concatenation); Table S4, each feature compared with the class token alone.

